# Consensus genetic map construction in connected multiparental populations

**DOI:** 10.64898/2026.12.03.771198

**Authors:** Chaozhi Zheng, Eligio Bossolini, Nataša Formanová, Antje Rohde, Martin P. Boer, Fred A. van Eeuwijk

**Author notes:** **Corresponding author:** Chaozhi Zheng, Mathematical & Statistical Methods – Biometris, Wageningen University & Research, PO Box 16, 6700AA, Wageningen, The Netherlands. KWS Saat SE, 37574 Einbeck, Germany.

## Abstract

To dissect the genetic architecture of complex traits, many multiparental populations have been recently produced in crops such as maize, since they have high genetic diversity compared to traditional biparental populations. Integrating data across multiple multiparental populations can further increase genetic diversity and quantitative trait loci (QTL) mapping power. Previously, we have developed a hidden Markov framework denoted by MagicMap_mma for map construction in a single multiparental population, which was implemented in Mathematica. In this work, we extend MagicMap_mma into MagicMap, which is implemented in the open-source and high-performance Julia language, for consensus map construction with many multiparental (or biparental) populations that may be connected by shared parents. MagicMap increases computational efficiency by iteratively analyzing each subpopulation, whereas MagicMap_mma considered all founders simultaneously and thus presented a computational constraint with increasing number of parents. In addition, MagicMap includes single-site genotype calling to account for allelic bias and overdispersion in genotyping by sequencing (GBS) data. We illustrated the utility of MagicMap with consensus genetic map construction across three maize multiparental populations with a common single nucleotide polymorphism (SNP) assay. We further showcased MagicMap by analyzing GBS data from a cross-pollinated apple population. The results show that not only is MagicMap well capable of analyzing GBS data, but it is also accurate and efficient for connected populations with many inbred or outbred parents.

## Introduction

Many multiparental populations have been recently produced for QTL mapping in crops such as maize (BAUER *et al*. 2013; DELL’ACQUA *et al*. 2015; PAN *et al*. 2016), since they have high genetic diversity compared to traditional biparental populations. For a given species, several multiparental populations, possibly connected through the use of the same parents, have sometimes become available for a given species. There are several advantages for QTL mapping with data integration over multiple populations: QTL segregation probability increases with the genetic diversity in the merged parents, mapping power increases with the merged population size, and mapping resolution increases with the total number of recombination breakpoints in the merged population. Nevertheless, a consensus map, i.e., a single genetic map across multiple populations, is a prerequisite for QTL mapping to benefit from integrating multiple multiparental populations.

Genetic map construction is a process of grouping, ordering, and spacing a collection of markers in a mapping population. Software packages for map construction in traditional biparental populations have been well developed, including JoinMap (VAN OOIJEN 2006), MSTmap (WU *et al*. 2008), and QTL IciMapping (MENG *et al*. 2015). Several software packages have been developed for map construction in a single multiparental population. However, most of them are restricted to specific population designs. For example, R/mpMap (HUANG and GEORGE 2011) and GAPL (ZHANG *et al*. 2019) worked only for pure-line populations derived from four-way or eight-way crosses, although the new version R/mpMap2 (SHAH *et al*. 2019) was extended for biparental and 16-way crosses. LepMap3 (RASTAS 2017) worked only for multiple full-sib families. R/qtl2 (BROMAN *et al*. 2019) focused on exact calculations for specific designs and worked only for called genotypes.

There have been few software packages for consensus genetic map construction across multiple multiparental populations. The approaches to consensus map construction can be roughly categorized into two groups. In two-step approaches, individual maps are first constructed for each population and then merged using software such as MergeMap (WU *et al*. 2011) and LP-merge (ENDELMAN and PLOMION 2014). In comparison with two-step approaches, one-step approaches work directly on the pairwise analyses between markers. For example, JoinMap (VAN OOIJEN 2006) integrated map by combining the underlying recombination frequencies from each population. Although two-step approaches are independent of whether each individual mapping population is biparental or multi-parental, most one-step approaches work only for multiple biparental populations.

Previously, we have developed a hidden Markov framework MagicMap_mma for map construction in a single multiparental population (ZHENG *et al*. 2019). MagicMap_mma, although allowing for flexible mating design, considered all founders simultaneously and thus presented a computational constraint with increasing number of founders. Here we develop MagicMap, an extension for a one-step approach to consensus map construction in connected bi- or multiparental populations. MagicMap iteratively analyzes founders in blocks such that the computational efficiency depends only on the size of founder blocks rather than the total number of founders. In addition, MagicMap is written in the open-source and high-performance Julia language (BEZANSON *et al*. 2017), instead of Mathematica (WOLFRAM RESEARCH 2016) for MagicMap_mma. Furthermore, since genotyping by sequencing (GBS) data are increasingly used and usually achieve high marker density, the second aim of this work is to extend for efficient map construction using GBS data, particularly accounting for possible allelic bias and overdispersion. In compare to MagicMap_mma, we develop MagicMap as an integrated pipeline that includes preparation steps for marker filtering and genotype calling from GBS data.

After describing the workflow of MagicMap for consensus map construction, we first evaluate genotype calling by simulation studies. We then perform sensitivity analyses for the key parameters of map construction and compare MagicMap with LPmerge (ENDELMAN and PLOMION 2014) using the twelve maize recombinant inbred line populations (denoted by 12RIL) (PAN *et al*. 2016). We illustrate the utility of MagicMap with consensus genetic map construction across three maize multiparental populations with a common SNP assay: the 12RIL, the double haploid nested association mapping (EUNAM) (BAUER *et al*. 2013), and the multiparent advanced generation inter-cross (MAGIC) (DELL’ACQUA *et al*. 2015). In addition, we illustrate MagicMap by analyzing GBS data from the apple cross-pollinated (CP) population (GARDNER *et al*. 2014). Finally, we discuss MagicMap in terms of one-step approaches and practical guides.

## Methods

### Overview of workflow

Figure 1 shows the workflow of MagicMap for consensus map construction in a subdivided population. A subdivided population is defined as a population consisting of many subpopulations, all offspring in each subpopulation having the same prior distribution of genomic contributions from the founders. For simplicity, a non-subdivided population can be regarded as a subdivided population consisting of one subpopulation. A multiparental population may have a single subpopulation such as the maize MAGIC (DELL’ACQUA *et al*. 2015) or have many subpopulations such as the maize EUNAM (BAUER *et al*. 2013). The workflow of MagicMap consists of four steps: data filtering, genotype calling, pairwise analysis and map construction, and map refinement. Each step is implemented separately. The second step is necessary only for GBS data in heterozygous populations. Note that MagicMap_mma consists only of the last two steps (ZHENG *et al*. 2019).

**Figure 1:**
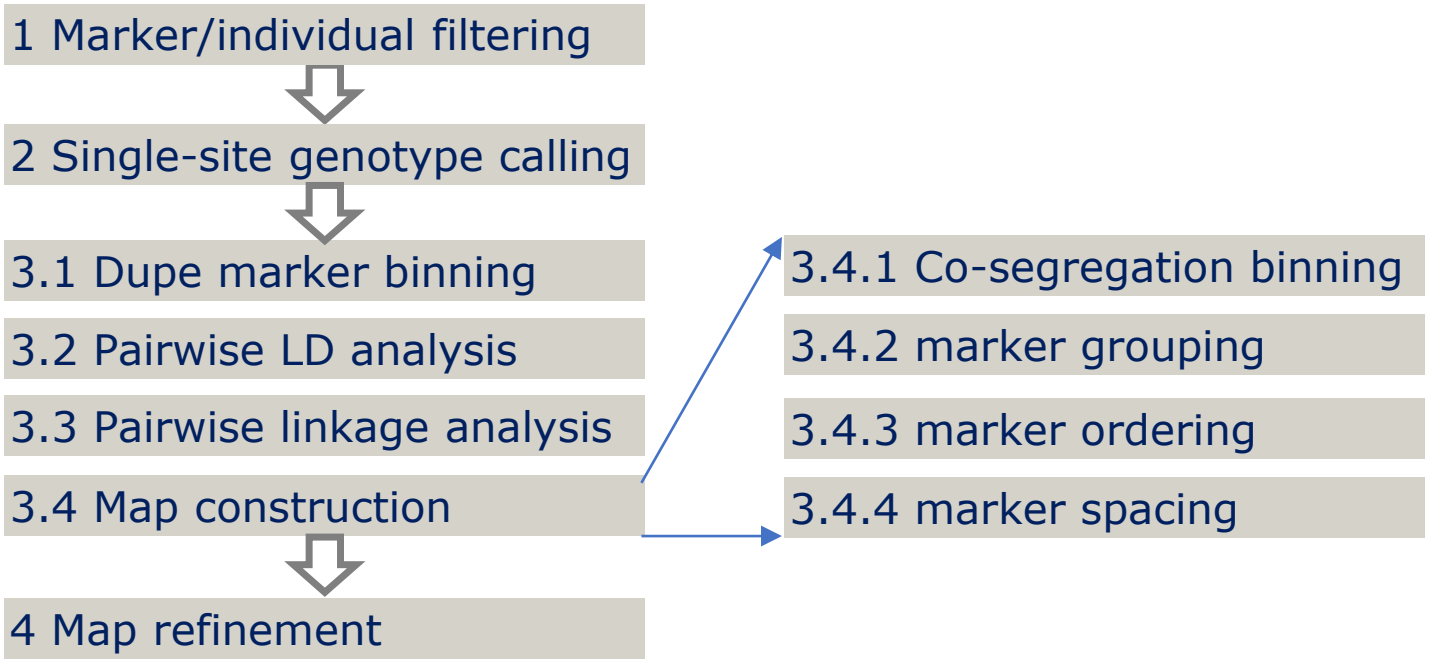
Workflow for consensus map construction. Each of the four steps is implemented separately. The second step is necessary only for heterozygous populations with GBS data.

MagicMap requires one input for genotypic data and the other input for population design; the latter can be provided either by a single pedigree or by specifying mating schemes for each subpopulation. Each subsequent step of the MagicMap workflow requires an input text file resulting from the previous step. We will explain each step in details in the following, focusing on the differences with MagicMap_mma.

### Data filtering

The step of data filtering sequentially applies several criteria or thresholds to clean data. We first remove small subpopulations and founders (and their offspring) with few offspring. We then remove duplicated offspring if the absolute pairwise allelic correlations are greater than the default threshold 0.99, keeping one of duplicates with the least missing genotypes.

We next test for monomorphic markers in each subpopulation with the null hypothesis of the minor allele frequency (MAF) being 0. At each marker, we perform founder genotype imputation or correction according to the major alleles in the subpopulations that are tested to be monomorphic at the marker; the shared founders’ genotypes are set to missing when the major alleles among monomorphic subpopulations are inconsistent. In addition, offspring genotypes in monomorphic subpopulations are non-informative and they are set to missing with the following rationales: improve the interpretability of allele-frequency filtering, increase computational efficiency in the downstream pairwise analysis, and minimize the effects of population subdivision on the linkage disequilibrium (LD) analysis.

After monomorphic tests, we delete markers with offspring missing fraction greater than a specified threshold and markers with MAF smaller than a specified threshold.

### Genotype calling

We first describe an approach to raw genotype calling for an individual at a site. Let *r*_0_ and *r*_1_ be the numbers of reads for reference allele 0 and alternative allele 1, respectively. The allelic depth data *y* = (*r*_0_, *r*_1_) is modeled by the following binomial distributions

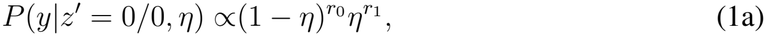

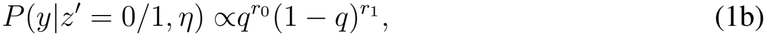

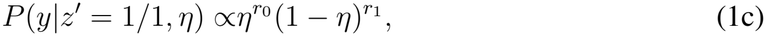

conditional on hidden unphased genotype *z*^*′*^. Here *η* denotes the sequence base error probability and *q* denotes allelic balance given heterozygous genotype and it is set to 1*/*2 (no allelic bias). The uninformative prior probabilities *p*(*z*^*′*^) are given by 0.25, 0.5, and 0.25 for *z*^*′*^ = 0*/*0, 0*/*1, and 1*/*1, respectively. The posterior probabilities of *z*^*′*^ are calculated conditional on a given *η*, and a genotype is called if its posterior probability is no less than default threshold 0.9. Briefly, the raw genotype calling is performed independently for each individual.

We extend the binomial model (equation 1) into a beta-binomial model (ZHENG *et al*. 2026). Specifically, the allelic balance *q* in equation 1b is further modeled by a beta distribution

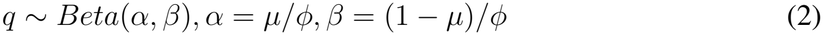

where shape parameters *α* and *β* are re-parameterized by mean *µ* and overdispersion *ϕ*. Thus *P* (*y*|*z*^*′*^ = 0*/*1, *η*) in equation 1b is modeled by a beta-binomial distribution that approaches the binomial model with *q* = *µ*_*q*_ if *ϕ* goes to 0^+^. Therefore, *µ* = 1*/*2 denotes no allelic bias and *ϕ* = 0 denotes no overdispersion.

We next describe an approach to single-site genotype calling for the whole population at a single site, extending the raw genotype calling by utilizing pedigree relationship between founders and offspring. Denoting by *g*_*f*_ the hidden genotype for founder *f* , **g** = *{g*_*f*_ *}* for all founders, and ***θ*** is a collection of error parameters to be specified. Conditional on **g** and ***θ***, offspring are assumed independent, and therefore the offspring data likelihood is given by

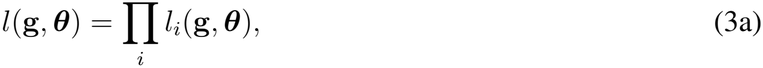

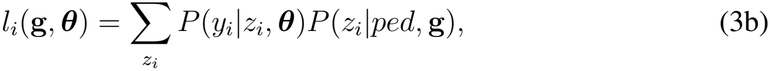

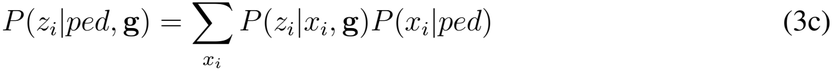

where *y*_*i*_ is the observed allelic depth data for offspring *i, z*_*i*_ is the hidden true genotype for offspring *i, x*_*i*_ describes which founders (or founder homologs if founders are outbred) the two alleles of *z*_*i*_ were descended from, and *ped* denotes a breeding pedigree or population design information. In equation 3c, *P* (*z*_*i*_|*x*_*i*_, **g**) indicates whether *z*_*i*_ matches the derived genotype that is determined by *x*_*i*_ and **g**, and *P* (*x*_*i*_|*ped*) can be calculated according to ZHENG *et al*. (2014, 2018b).

Denoting by *ϵ* allelic error probability that is independent of read depths and setting ***θ*** = *{ϵ, µ, ϕ, η}*, the *P* (*y*_*i*_|*z*_*i*_, ***θ***) in equation 3b is given by

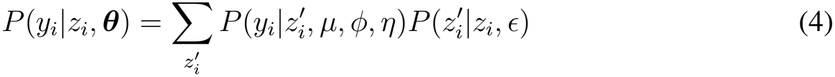

where 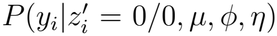 or 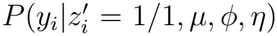 is given by equation 1a or 1c, respectively, and 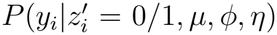 is given by equations 1b and 2. Here *P* 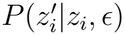 is given by the random allelic error model: an error occurs for each allele with probability *ϵ*, and if it occurs the resulting allele is the other; see also Table S1 of Zheng *et al*. (2015).

To complete the model for the single-site genotype calling, we need to specify prior distributions for **g** and ***θ***. The hidden founder genotypes are *a priori* independent among founders, and the prior distribution for founder *f* is given by the posterior distribution *p*(*h*_*f*_ |*y*_*f*_ , ***θ***) conditional on the allelic depth data *y*_*f*_ , where founder and offspring are assume to have the same error parameters ***θ***. It holds that *p*(*g*_*f*_ |*y*_*f*_ , ***θ***) *∝ p*(*y*_*f*_ |*g*_*f*_ , ***θ***)*p*(*g*_*f*_), where *p*(*y*_*f*_ |*g*_*f*_ , ***θ***) is given by equation 4, and *p*(*g*_*f*_) has equal probability 0.5 for *g*_*f*_ = 0*/*0 or 1*/*1 if founders are inbred, and otherwise it is given by the uninformative prior *p*(*z*^*′*^). We then specify a prior distribution for ***θ*** = *{ϵ, µ, ϕ, η}*. We fix *ϵ* = 0.005 and we assign weakly informative prior distributions independently for *µ, ϕ*, and *η*: a beta distribution Beta(1.01, 1.01) for *µ* that is symmetric around *µ* = 1*/*2, an exponential distribution for *ϕ* with mean 0.3, and a beta distribution Beta(1, 199) for *η* with mean 0.005.

Single-site genotype calling performs analyses first for founders and then for offspring. To quantify uncertainties in the founder genotype calling, we sample the posterior distribution of **g** and ***θ*** using the Gibbs sampler (Gelman *et al*. 2013), where the posterior distribution is proportional to the product of the likelihood in equation 3a and the prior distributions for **g** and ***θ***. In each iteration of the Gibbs sampler, the hidden founder genotypes are first sampled, and then the error parameters ***θ*** are alternatively optimized. To reduce computational time, the initial 20 iterations are discarded and the subsequent 200 sampling iterations are used to approximate the posterior distribution of **g** and ***θ***. The resulting marginal posterior distribution of **g** is used to obtain called founder genotypes **g**^*\**^ with default threshold 0.9, and the resulting marginal posterior distribution of ***θ*** is summarized by their mean ***θ***^*\**^. In the subsequent offspring genotype calling, we first calculate posterior probability *P* (*z*_*i*_|*y*_*i*_, ***θ***^*\**^) *∝ P* (*y*_*i*_|*z*_*i*_, ***θ***^*\**^)*P* (*z*_*i*_) and then call genotype for offspring *i* with threshold 0.9, where *P* (*z*_*i*_) is given by the uninformative prior 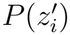 and we use *P* (*z*_*i*_) rather than *P* (*z*_*i*_|*ped*, **g**^*\**^) in equation 3b to circumvent missing and errors in **g**^*\**^.

For comparison, we denote by *RawCall* the raw genotype calling defined by equation 1 with base error probability *η* = 0.001 and no allelic bias (*q* = 1*/*2). To study the effects of error parameters, we denote by *SSC*(*i*) the single-site genotype calling by inferring the first *i* parameters of *{µ, ϕ, η}*; the default values are *µ* = 1*/*2, *ϕ* = 0, and *η* = 0.001 if they are not inferred.

### Pairwise analysis

The marker binning, the same as that of MagicMap_mma (Zheng *et al*. 2019), is based on a constructed undirected graph with each edge indicating if a pair of markers have duplicated genotypes except missing data.

After binning, we perform pairwise LD analysis for the representative markers from each bin. In the LD analysis, for each pair of markers we first calculate LD, measured as the squared allelic correlation *ρ*^2^. Then we calculate the logarithm of the odds (LOD) score for the independence G-test only if *ρ*^2^ is larger than a specified threshold. The results are saved only if the LOD score is larger than a specified threshold. In comparison with MagicMap_mma, the extra *ρ*^2^ based filtering can increase computational efficiency, since the calculation of *ρ*^2^ is much faster than the independent test.

The linkage analysis is subsequently performed for each pair of markers passing the filtering of the LD analysis. We partition founders into blocks such that each block must be a subset of the founders of a subpopulation, a key difference from the linkage analysis of MagicMap_mma (Zheng *et al*. 2019). The likelihood parameters include recombination fraction and haplotypes for each founder block. In each iteration, we alternatively estimate one of likelihood parameters, conditional on the other current values. As a result, the computational efficiency mainly depends on the size of block, rather than the total number of founders for MagicMap_mma.

Specifically, the likelihood *l*(*r*, **h**_1_, **h**_2_, …) for genotypic data at two markers is a function of recombination fraction *r* and haplotypes **h**_*b*_ for founder block *b* = 1, 2, … at both markers; it implicitly depends on the default genotypic error rates for founders and offspring. The prior distribution of *r* is uniform and the prior distribution of **h**_*b*_ is discrete uniform. The number of possible values for **h**_*b*_ is the product of the number of possible phased genotypes over the founders in block *b*.

### Map construction

Similar to the duplicated marker binning, cosegregation binning is first performed, based on a constructed undirected graph with each edge indicating a pair of co-segregating markers, that is, the recombination fraction between them is nearly zero (.e.g, *≤* 10^*−*4^). By default, cosegregation binning is performed only when the average number of markers per chromosome is larger than 1000. Subsequently, we construct map for the representative markers using the algorithm that is similar to MagicMap_mma, and we explain the main differences in the following.

Before each step of marker grouping, ordering, and spacing, a sparse similarity matrix is constructed based only on pairwise linkage analysis for the sake of simplicity, whereas MagicMap_mma was based on both linkage and LD analyses. The sparsity is determined by the linkage LOD threshold *C*_*link*_ and the number *k*_*nn*_ of nearest neighbor. Specifically, a weighted undirected graph is constructed from the similarity matrix, where each edge is weighted by the similarity, that is, one minus the recombination fraction that is scaled from 0 to 1. And a sparse similarity graph is obtained by removing edges with corresponding LOD scores being less than *C*_*link*_ and keeping each marker having at most *k*_*nn*_ nearest neighbors. By default, MagicMap sets *k*_*nn*_ for grouping to the nearest integer to 10% of the total number of markers, and set *C*_*link*_ to the upper bound that preserves graph connectivity.

The marker grouping uses the spectral clustering algorithm (Shi and Malik 2000) with two inputs: a Laplacian matrix and the number *k*_*cl*_ of clusters, where the Laplacian matrix is obtained from the constructed sparse similarity matrix. One feature of MagicMap is to estimate *k*_*cl*_ using the average silhouette approach (Rousseeuw 1987). Specifically, for each *k*_*cl*_ in the input range for the number of clusters, we first perform spectral clustering and then obtain the average silhouette from the silhouette coefficients for each marker; the silhouette coefficient of a marker is a measure of how well the marker lies within its own cluster compared to other clusters (Rousseeuw 1987). We obtain the best *k*_*cl*_ by maximizing the average silhouette; in practice, the maximization objective is slightly modified by the *k*_*cl*_- and (*k*_*cl*_ + 1)-th eigenvalues of the Laplacian matrix that are in a non-decreasing order in the spectral clustering, since the eigenvalue difference can be used as a qualitative measure of clustering quality (von Luxburg 2007).

The marker ordering uses the spectral ordering algorithm (Ding and He 2004). Instead of the previous *k*_*nn*_ for marker grouping, we set *k*_*nn*_ = *M* ^9*/*14^, a function of the number M of markers in the group, according to the sensitivity analysis in the *Results* section.

The marker spacing is based on the least square estimation using the non-zero values in the sparse similarity matrix, which has been used in JoinMap (Stam 1993). In comparison, MagicMap_mma was based on the recombination fractions between successive markers.

The resulting map is for the representative markers, and it is enlarged by the binned markers in the duplicated marker binning and cosegregation binning. The positions of binned markers are set to the same as their representatives, and the ordering of markers within each bin is permuted.

### Map refinement

This step is separately implemented in the MagicImpute package for genotype imputation, where iterative map refinement is included; see Zheng *et al*. (2026) for the detailed description. Briefly, genotype imputation in MagicImpute can be divided into two stages: founder imputation and offspring imputation, and the first stage iteratively performs the following steps: founder imputation and phasing for outbred founders, founder error correction, infer genotypic error rates, marker deletion, refine local marker ordering, and infer inter-marker distances. Particularly, it extended the single-locus genotypic data model into multi-locus approach to account for various types of errors in GBS data.

### Algorithm evaluation

We evaluated genotype calling by simulating CP populations. The data simulation has been described in the previous studies (Zheng *et al*. 2015, 2018a, 2019). In the following, we described the simulation of sequence reads and the variation of error rates among markers. We simulated three CP population with size 200 and overall average depth 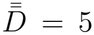, 10, and 20, respectively, and for each population we simulated five linkage groups with genetic length 100 cM and 200 markers for each group. Specifically, we performed simulations in the following four steps. We first simulated sequence depth at each marker: an average depth 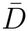 was drew from an exponential distribution with mean 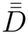 , and a read depth *D* for each individual (founder or offspring) was drew from a Poisson distribution with mean 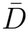. We then simulated additional missing: a missing probability *p*_*miss*_ for all individuals was drew from a Beta distribution Beta(1, 19) with mean 0.05, and the read depth *D* for each founder (or each offspring) was set to 0 with probability *p*_*miss*_. We next simulated the values of error parameters at each marker: drew *ϵ* from a Beta distribution Beta(1, 99) with mean 0.01, *µ* from a Beta distribution Beta(3, 3) with mean 0.5, *ϕ* from an exponential distribution with mean 0.2, and *η* from a Beta distribution Beta(1, 499) with mean 0.002. At last, we simulated allelic depths *r*_0_ and *r*_1_ = *D−r*_0_ according to the beta-binomial model in equations 1-2 and 4.

We evaluated MagicMap by the apple CP (Gardner *et al*. 2014) and three maize populations: the 12RIL (Pan *et al*. 2016), the EUNAM (Bauer *et al*. 2013), and the MAGIC (Dell’Acqua *et al*. 2015); see Table 1 for a summary of the four datasets. We compared the estimated apple map with the results of JoinMap and the physical map (Gardner *et al*. 2014) and compared the estimated maize map with the physical map (Dell’Acqua *et al*. 2015). In addition, we performed sensitivity analyses and compared MagicMap with LPmerge using the 12RIL. In the comparison of two maps, we calculated the Kendall correlation *τ* between the two orderings in a chromosome. For the apple CP with apparently unreliable physical map, we further performed haplotype reconstruction using the estimated maps and compared the posterior numbers of recombination breakpoints with the prior expectations.

**Table 1:**
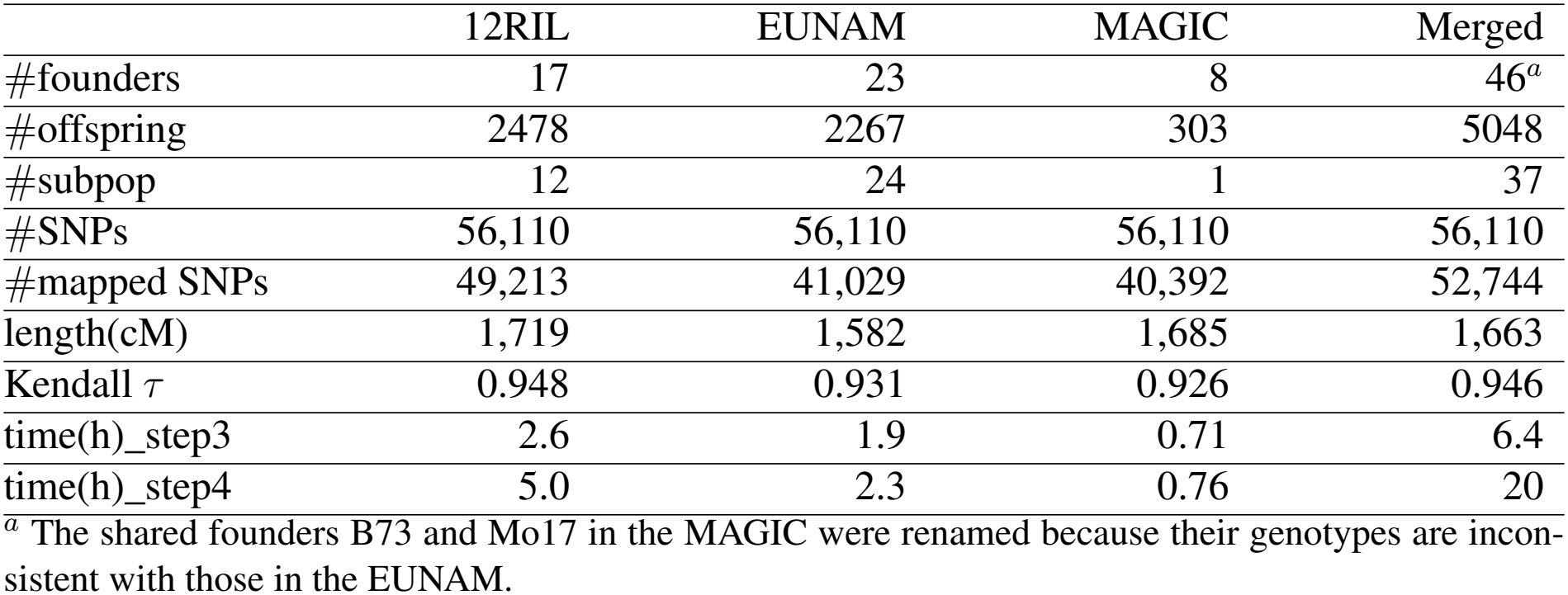
Summary of consensus map construction for the three maize populations.

|  | 12RIL | EUNAM | MAGIC | Merged |
|---|---|---|---|---|
| #founders | 17 | 23 | 8 | 46<sup>*a*</sup> |
| #offspring | 2478 | 2267 | 303 | 5048 |
| #subpop | 12 | 24 | 1 | 37 |
| #SNPs | 56,110 | 56,110 | 56,110 | 56,110 |
| #mapped SNPs | 49,213 | 41,029 | 40,392 | 52,744 |
| length(cM) | 1,719 | 1,582 | 1,685 | 1,663 |
| Kendall *τ* | 0.948 | 0.931 | 0.926 | 0.946 |
| time(h)_step3 | 2.6 | 1.9 | 0.71 | 6.4 |
| time(h)_step4 | 5.0 | 2.3 | 0.76 | 20 |

<sup>*a*</sup> The shared founders B73 and Mo17 in the MAGIC were renamed because their genotypes are inconsistent with those in the EUNAM.

## Results

### Evaluation of genotype calling

Figure 2 compares different models for genotype calling in the simulated CP. The genotypic calling error rate is measured by discordance, the fraction of called genotypes being different from true values. As expected, increasing the overall average read depth 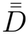 from 5 to 20 resulted in smaller genotypic errors and missing fractions for both founders and offspring. The single-site calling for founders resulted in smaller genotypic error and missing fractions than the raw genotype calling (Figure 2A&C), since the former can utilize offspring data to impute and correct founder genotypes. In comparison, the single-site calling for offspring reduced the genotypic errors at a cost of slightly large missing fractions (Figure 2B&D).

**Figure 2:**
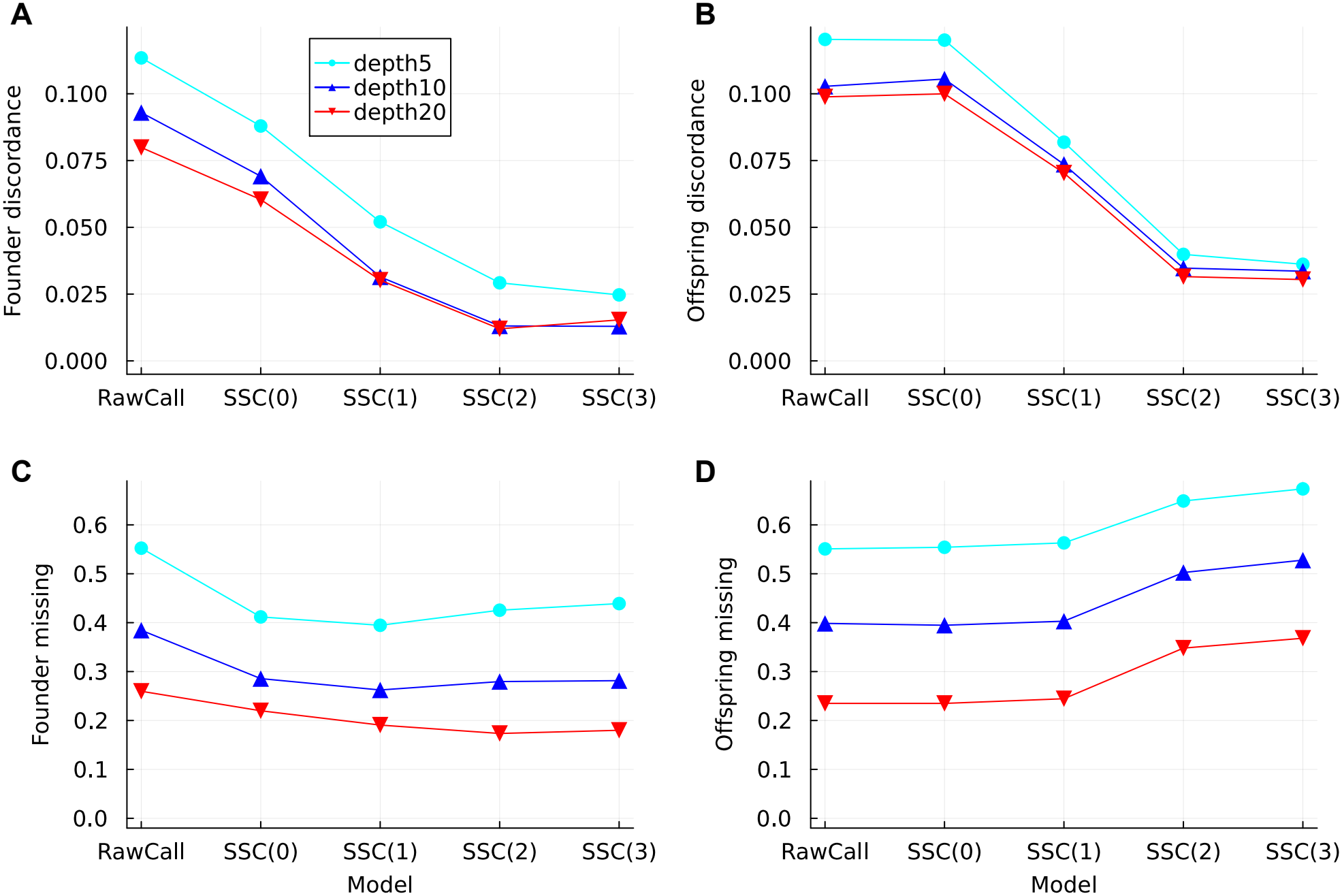
Genotype calling in the simulate CP of size 200 with mean depth 5, 10, or 20. The default calling threshold is 0.9. (A-B) Fractions of called genotypes being different from true values in founders and offspring, respectively. (C-D) Fractions of uncalled genotypes in founders and offspring, respectively.

The genotypic discordances in founders and offspring generally decreased with the nested model size for the single-site calling (Figure 2A-B). The effect sizes depended on the differences between the simulated true values and the default fixed values of error parameters, and therefore the small difference 0.001 for the sequence base error probability *η* resulted in little further improvement.

### Sensitivity to MagicMap parameters

Figure 3A-B show the sensitivity of marker grouping to the input number of clusters. There was a relative large gap between the 10-th and 11-th eigenvalues (Figure 3A) for maize with 10 linkage groups. Figure 3B shows that as expected the maximum average silhouette was at the number 10 of linkage groups.

**Figure 3:**
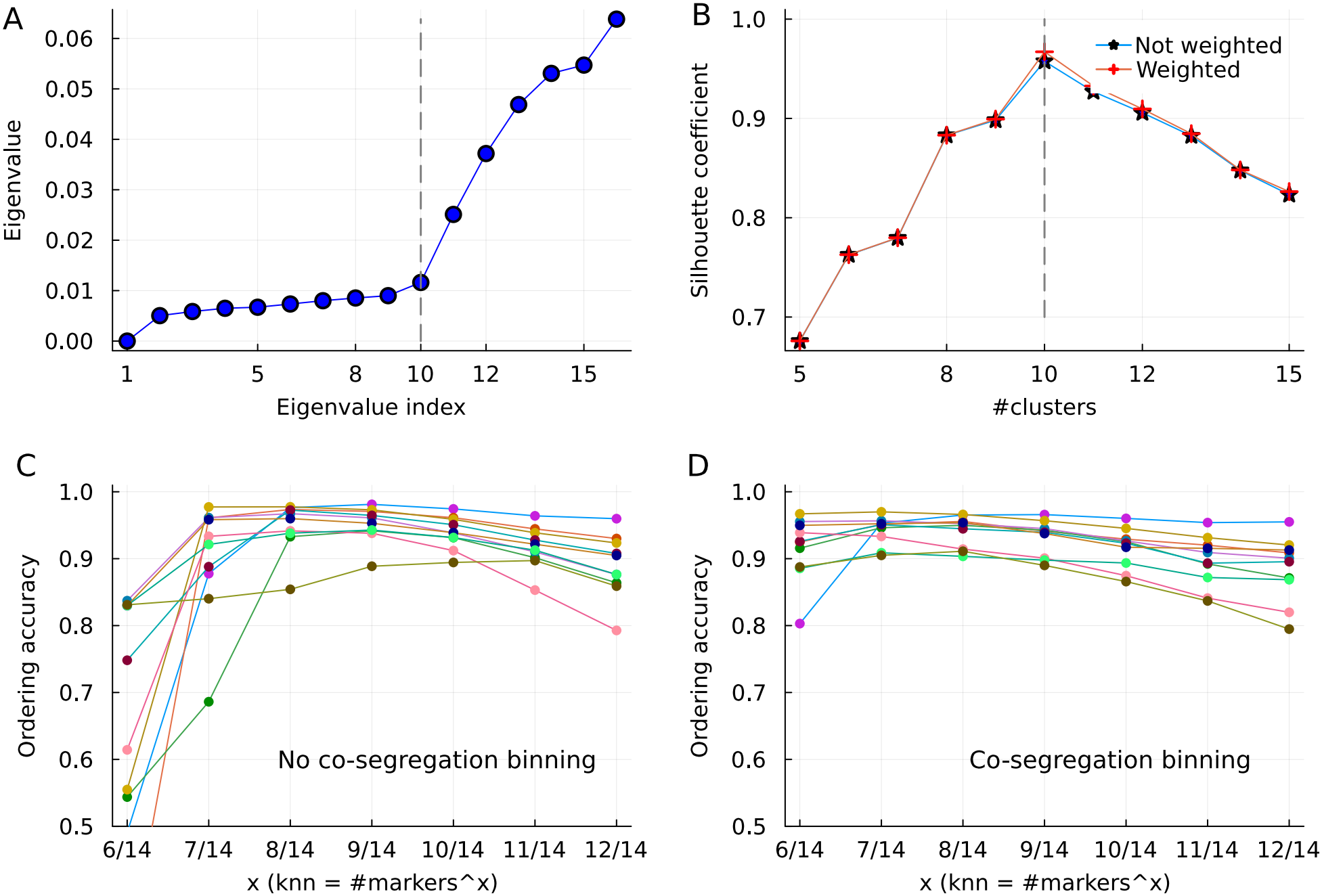
Sensitivity analysis for map construction parameters. (A) Eigenvalues resulted from spectral clustering for marker grouping. (B) Average Silhouette for each specified number of clusters. (C-D) Ordering accuracy without and with cosegregation binning, respectively. Each line denotes a linkage group.

Denoting by *M* the number of markers in a given linkage group, the sensitivity of marker ordering accuracy to the number *k*_*nn*_ = *M* ^*x*^ of nearest neighbors indicated that the maximum accuracies occurred at *x* either around 9*/*14 without cosegregation binning or around 8*/*14 with cosegregation binning (Figure 3C-D). As shown in Figure S1, a small *k*_*nn*_ resulted in a good local ordering but many long-range mis-orderings, whereas a large *k*_*nn*_ resulted in a good long-range ordering but many local mis-orderings. The sensitivity was less severe in the presence of cosegregation binning, probably because the binning can reduce the excessive number of nearest neighbors for the markers around chromosome centromeres.

### Comparison with the other software

We compared MagicMap with LPmerge (Endelman and Plomion 2014) using the 12RIL (Pan *et al*. 2016). For LPmerge, the genetic maps for each of the 12 subpopulations were first constructed using MagicMap and then the individual maps with high ordering accuracy were merged. As shown in Figure 4A-B for the sub-dataset with a faction 0.1 of markers, the ordering accuracies from MagicMap were similar to the averages among the individual maps, much larger than those from LPmerge. Figure 4B shows that LPmerge was not well capable of merging markers around centromeres, even though all individual maps had good marker ordering.

**Figure 4:**
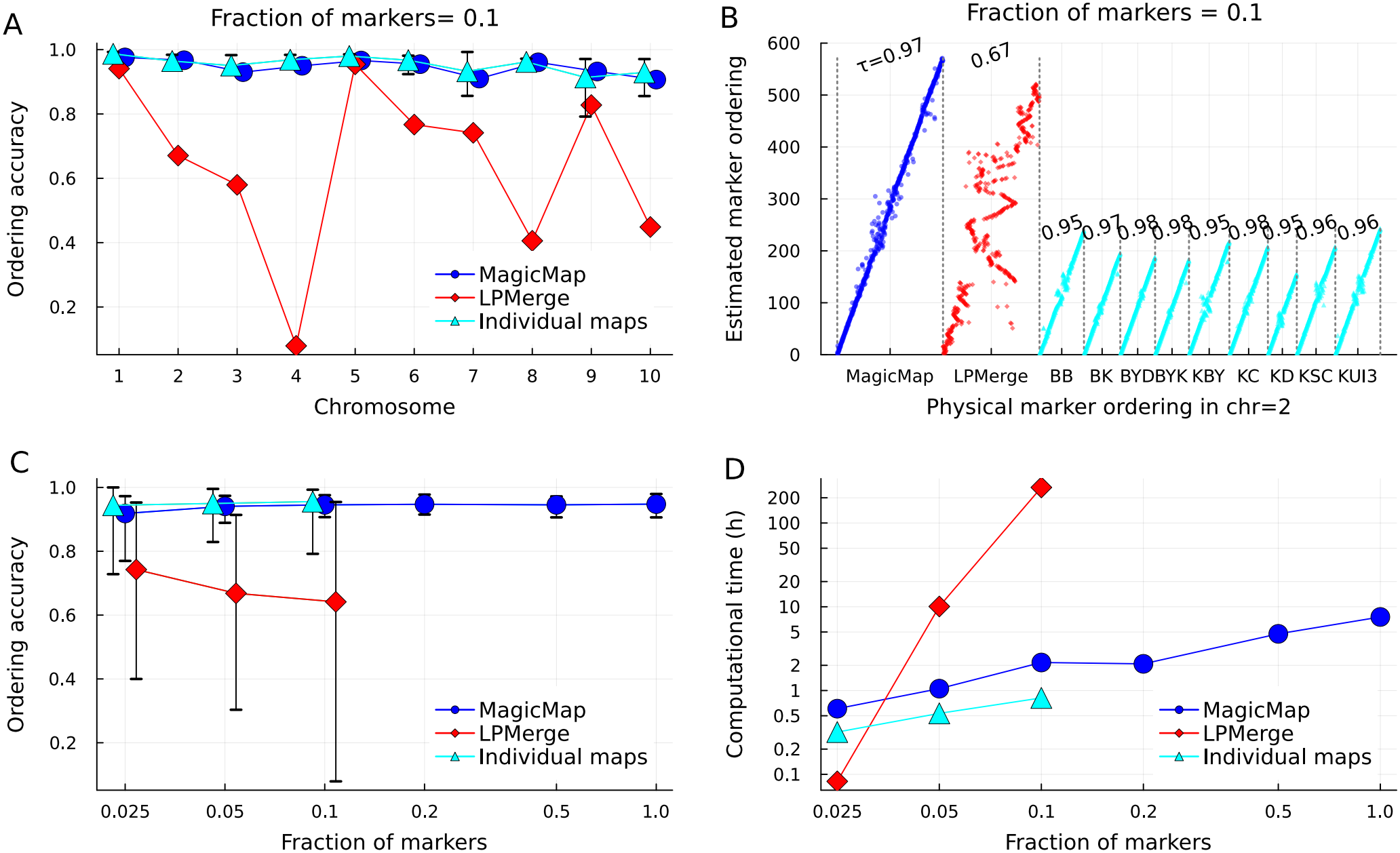
Comparisons of MagicMap with LPmerge. (A) Ordering accuracies for each chromosome obtained from a sub-dataset with 10% markers. The error bars show the minimum and maximum of accuracies among individual maps. (B) Comparisons of estimated ordering with physical ordering for chromosome 2 obtained from the sub-dataset with 10% markers. (C) Ordering accuracies for a list of sub-datasets. The error bars show the minimum and maximum of accuracies among chromosomes. (D) Computation times in hour. The computation times for individual maps were summed.

Figure 4C shows similar higher ordering accuracies from MagicMap for more sub-datasets. As shown in Figure 4D, the computational time of LPmerge increased much faster with the number of markers than MagicMap, and LPmerge was thus practically infeasible for the sub-datasets with marker faction > 0.1 in the 12RIL.

MergeMap (Wu *et al*. 2011) failed in the consensus map construction for the three sub-datasets.

### Evaluation by the maize data

We illustrated consensus map construction by MagicMap for each of the three maize populations and the merged population. As shown in Figure 5 and Table 1, the four genetic maps were quite consistent with the physical map. The fractions of markers with inconsistent grouping were less than 1% and the ordering accuracies were mostly greater than 90%. The number of mapped markers for the merged population was only slightly more than those for the three individual maize populations, most likely because the three populations had a common SNP assay and the number of subpopulations was saturated. The genomic lengths for all the genetic maps were around 17 Morgans (Table 1), similar to the previous results ranging from 1689 to 2237 cM (Ganal *et al*. 2011; Liu *et al*. 2015; Pan *et al*. 2016; Su *et al*. 2017). Further evaluation by haplotype reconstruction shows that the estimated densities of recombination breakpoints for most offspring were around the prior expected values, although 1.9% offspring were labeled as outliers because of excessive breakpoints (Figure 5B).

**Figure 5:**
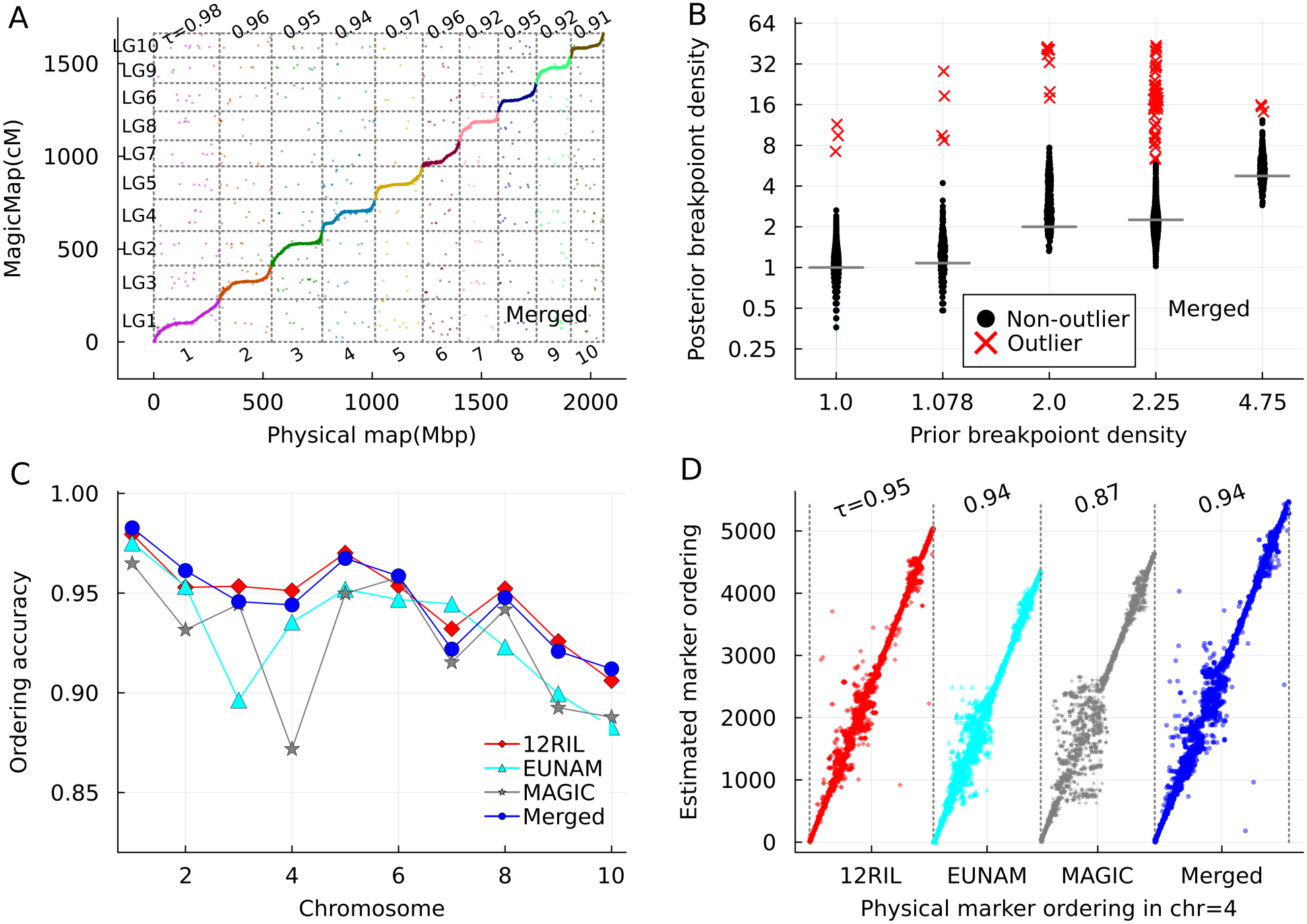
Consensus map construction for the three maize populations. (A) Comparison of MagicMap with the physical map for the merged population (12RIL + EUNAM + MAGIC). The top values denote ordering accuracies for each linkage group. (B) Dot plot of prior vs posterior recombination breakpoint density (per Morgan) for each offspring. The results were obtained from haplotype reconstruction using the consensus map for the merged population. The prior densities are shown as categories on the x-axis and as horizontal gray lines. (C) Ordering accuracies for the four genetic maps in each chromosome. (D) Comparisons of estimated ordering with the physical ordering in chromosome 4 for each of the four genetic maps.

Figure 5C shows that the ordering accuracies for all the chromosomes. The accuracies for the MAGIC were on the average lower than those for the 12RIL and the EUNAM, probably because each offspring in the MAGIC was descended from more founders that those in the 12RIl and the EUNAM. The accuracies for the EUNAM were generally lower than those for the 12RIL, probably because the former had smaller subpopulation sizes. Most importantly, the accuracies for the merged population were similar to those for the 12RIL. This is further shown in Figure 5D: around centromeres the marker orderings for the 12RIL and the merged population were similar, and they were more accurate than those for the MAGIC.

### Evaluation by the apple data

We illustrated map construction by MagicMap for the Apple CP with low depth GBS data (Gardner *et al*. 2014). Both single-site and raw genotype calling were not well consistent with the physical map (Figure 6A-B): the fractions of inconsistent grouping markers are 0.190 and 0.192, respectively. Since the average silhouettes resulting from MagicMap grouping were very high (>0.95), the inconsistency is very likely because the physical map has low quality (Di Pierro *et al*. 2016).

**Figure 6:**
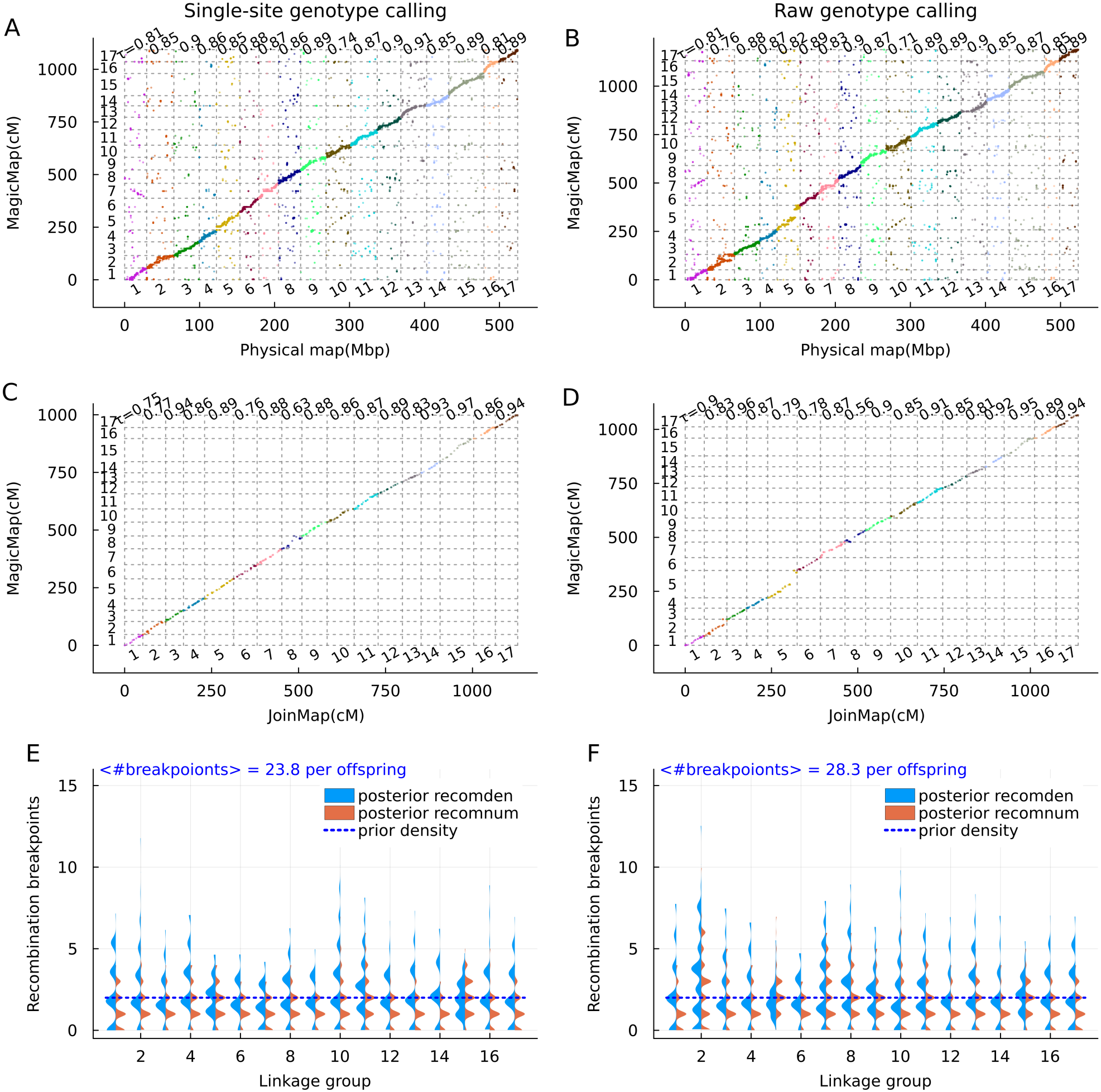
Genetic map construction for the apple CP with low-depth GBS data. The left and right panels show the results based on single-site and raw genotype calling, respectively. (A-B) Comparisons of MagicMap with the physical map. (C-D) Comparisons of MagicMap with JoinMap. The values on the top of panels A-D denote ordering accuracies for each linkage group. (E-F) Estimated number of recombination breakpoints using the constructed genetic map. Here “recomnum” denotes the number of breakpoints per offspring for each linkage group and “recomden” denotes the number of breakpoints per Morgan per offspring.

Figure 6C-D show that the results of MagicMap were consistent with JoinMap (Gardner *et al*. 2014) except for the inversion in chromosome 8. However, the chromosomal inversion might not be true, considering that it was absent in the comparisons of MagicMap with the physical map. On the other hand, the numbers of mapped markers were 12, 247 and 14, 423 for MagicMap with the single-site and raw genotype calling, respectively, much more than 1994 for JoinMap, because the latter was obtained by Gardner *et al*. (2014) using stringent filtering criteria for reliable genotype calling.

Very likely, MagicMap with the single-site calling outperformed the raw calling. Figure 6A-B shows that the single-site calling resulted in average 1.3% higher ordering accuracies than the raw calling. Particularly, the raw calling resulted much worse ordering in chromosome 2. In addition, Figure 6E-F shows that the single-site calling resulted in 15% fewer recombination breakpoints than the raw calling.

## Discussion

### One-step vs two-step approaches

We have developed MagicMap for consensus map construction in a subdivided population, where subpopulations may be connected by shared parents. JoinMap is a popular one-step approach to consensus map construction, and it calculates mean recombination fractions and combined LODs based on the numbers of recombinant and non-recombinant gametes and the LODs for each subpopulation (Van Ooijen 2006). In comparison, MagicMap performs linkage analysis directly for each pair of loci. As a result, MagicMap can appropriately account for missing genotypes and unknown phases in shared founders, whereas JoinMap ignores founder sharing.

The two-step approaches such as LPmerge (Endelman and Plomion 2014) and MergeMap (Wu *et al*. 2011) work with individual genetic maps of each subpopulation, and thus original genotypic data are not required. However, they have several intrinsic limitations. First, the size of each subpopulation has to be large enough for reliable individual map construction, which is often not satisfied when there are many subpopulations with many founders. Second, it is challenging to specify the weights of each subpopulation for map integration, which depend on both size and mating design of each subpopulation. Lastly, both LPmerge and MergeMap integrate maps independently for each linkage group, regardless of inconsistent grouping among individual maps.

Our results have shown that MagicMap is more accurate than LPmerge, particularly around chromosome centromeres. This is probably because MagicMap makes full use of genotypic data; the pairwise similarity matrix resulting from linkage analyses provides more information than individual genetic maps. Specifically, small recombination frequencies around chromosome centromeres can be estimated more accurately from merging subpopulations than from each subpopulation. As a result, many markers around centromeres are almost at the same position in individual genetic maps.

Our results have also shown that the computational time of MagicMap scales better with the number of markers than that of LPmerge, very likely because of the differences in algorithms and implementations. Specifically for MagicMap, pairwise LD analyses usually keep less than 10% pairs of markers for subsequent linkage analyses, and the cosegregating marker binning expedites map construction and refinement. In comparison, the two-step approaches such as LPmerge and MergeMap need to address the conflicts of ordering among individual maps, and the number of conflicts is expected to increase very quickly with the number of markers.

### Practices for using MagicMap

It is recommended to use MagicMap as an integrated pipeline for consensus map construction. The first but foremost step of data filtering is relatively straightforward. One distinguishable feature is that non-informative genotypes in monomorphic subpopulations are reset to missing, reducing the impact of population structure, that is, the systematic difference in allele frequencies between subpopulations. Therefore, a large missing threshold can be set as long as there are more or less 100 observed genotypes at each marker, and a MAF threshold can be set according to the number of founders in each subpopulation instead of the total number of founders.

The second step of genotype calling can also filter out low-quality markers, since it is performed one by one and each marker is saved only if it passes the filtering criteria for missing fraction and MAF. Although software such as updog (Gerard *et al*. 2018) can also account for allelic bias and overdispersion in GBS data during genotype calling, they generally cannot incorporate multi-generation pedigree.

The third step is core for map construction. It is mostly not necessary to change the default values of the parameters such *k*_*nn*_ for marker ordering, since they have been extensively evaluated with simulated and real data. The number of linkage groups is usually known and it is thus worthwhile to specify it. The LOD threshold for clustering can be estimated internally, and it can be set manually in the case of unexpected marker grouping. However, it would be more effective to increase the filtering stringency in the previous steps.

The last step of map refinement is quite time-consuming (Table 1), despite that such improvement might have only minor effects on the downstream QTL mapping. In the case of very high marker density, it is recommended to perform map refinement only for representative markers and skip map refinement after enlarging map with binned markers, since the later sub-step takes the majority of computation time, and it is challenging to refine the ordering of markers with each bin.

If a reliable physical map is available, the second and third steps can be skipped, and the last step can be used to infer inter-marker genetic distances, conditional on physical marker grouping and ordering. On the other hand, if founders in experimental crosses come from different species or subspecies, genetic map construction is typically required.

## Conclusion

In summary, MagicMap provides a natural way to integrate multiple populations for consensus genetic map construction. And it is accurate and efficient for a connected population with dozens of founders and tens of thousands of markers.

## Data availability

Each step of the workflow is implemented in a package of the RABBIT software written in the Julia language (Bezanson *et al*. 2017). RABBIT is available from the web site: https://github.com/biometris/RABBIT. There are also command line interfaces for running RABBIT in Windows, Linux, or macOS shells. The data simulations were performed using MagicSimulate in the RABBIT, and the number of recombination breakpoints and the posterior ancestral probabilities were calculated from imputed genotypic data using MagicReconstruct in the RABBIT. The real data for the three maize populations and the apple CP were downloaded based on the supplemental information of Pan *et al*. (2016), Bauer *et al*. (2013), MAGIC Dell’Acqua *et al*. (2015), and Gardner *et al*. (2014), respectively.

## Acknowledgments

This work was funded by BASF Belgium Coordination Center CommV. Author contributions: A.R. and F.E contributed to conceptualization. C.Z. developed the algorithm, implemented into the software, and wrote the first draft of the manuscript. E.B. and N.F. tested the software and provided valuable feedback. All authors provided critical comments. All authors read and approved the final manuscript.

## File S1

### Technical details on data analyses

We performed data analyses using RABBIT v1.3.7. See the online manual https://github.com/Biometris/RABBIT for all RABBIT functions. We used LPmerge v1.3 for the comparisons.

### Sensitivity analyses

We performed sensitivity analyses using the 12RIL. First, we performed data filtering using the function `magicfilter` in the RABBIT

~~~
magicfilter(genofile,pedfile;
    minmaf = 0.05,
    missfilter = (f,o) -> o < 0.95,
    isfilterdupe = true,
)
~~~

where `genofile` is the required genotypic data file in the VCF format, `pedfile` is the pedigree file, `minmaf` filters for markers with minor allele frequency *>*= 0.05, `missfilter` filters for markers with genotype missing fraction in offspring *<* 0.95, and `isfilterdupe` specifies whether to remove duplicated offspring.

We then performed map construction using the function `magicmap` in the RABBIT

~~~
magicmap(genofile2,pedfile2;
    model = "depmodel",
    minncluster = 5,
    maxncluster = 15,
)
~~~

where `genofile2` and `pedfile2` resulted from `magicfilter`, `model=“depmodel”` specifies the population is homozygous, and `minncluster` and `maxncluster` specify the minimum and the maximum number of linkage groups.

Lastly, we studied the effects of `knnorder` that specifies the number of nearest neighbors for ordering markers. We used the function `construct`, the last sub-step of `magicmap` in the `MagicMap` package in the RABBIT

~~~
MagicMap.construct(linkagefile;
    ldfile,
    ncluster = 10,
    isrfbinning,
    knnorder = x->x^(p/14),
)
~~~

where *p* = 6, …, 12, `linkagefile` resulted from the sub-step of linkage analysis of `magicmap`, `ldfile` resulted from the sub-step of LD analysis of `magicmap`, `ncluster` is set to the estimation of `magicmap`, and `isrfbinning` specifies whether to perform cosegregation binning.

### Comparisons with LPmerge

We compared MagicMap with LPmerge using the 12RIL. First, we performed data filtering for each of the 12 subpopulations using the function `magicfilter` in the RABBIT

~~~
magicfilter(genofile,pedfile;
    snpsubset = 1:thin:10^6,
    minmaf = 0.1,
    missfilter = (f,o) -> o < 0.9,
    isfilterdupe = true,
)
~~~

where `thin` denotes taking every *thin−*th markers with `thin` = 40, 20, 10, and 1. For the whole `12RIL`, we used `minmaf = 0.05` and `missfilter = (f,o) -> o < 0.95`.

We then performed map construction using the function `magicmap` in the RABBIT

~~~
magicmap(genofile2,pedfile2;
    model = "depmodel",
    ncluster = 10
)
~~~

for each of 12 subpopulations in the 12 RIL and for the whole `12RIL`. Here `genofile2` and `pedfile2` resulted from `magicfilter` and `model=“depmodel”` denotes the population is homozygous.

We next performed map refinement for each map using the function `magicimpute` in the RABBIT

~~~
magicimpute(genofile2,pedfile2;
    model = "depmodel",
    mapfile = mapfile_resulted_from_magicmap,
    skeletonsize = 100
)
~~~

where `mapfile` resulted from `magicmap` and `skeletonsize=100` denotes selecting 100 skeleton markers to piece-wisely scale the final genomic length.

We aligned each individual genetic map with the physical map and then selected subpopulations with reasonable good marker grouping and ordering when compared with the physical map. We obtained 8, 10, and 9 individual maps for `thin` = 40, 20, and 10, respectively. We merged individual maps using the function LPmerge

~~~
LPmerge(indmaps_LG, max.interval=1)
~~~

where `indmaps_LG` is a list of individual maps for a given linkage group and a given `thin`, `max.interval` is a whole number specifying the maximum interval size between bins to include in the objective function according to the LPmerge manual. We did not test different values of `indmaps_LG` because of lengthy computation time.

### Maize data

We described the workflow for analyzing the four datasets: the 12RIL, the EUNAM, the MAGIC, and the merged population.

First, we performed data filtering using the function `magicfilter` in the RABBIT

~~~
magicfilter(genofile,pedfile;
    mono2miss = true,
    minmaf = 0.05,
    missfilter = (f,o) -> o < 0.95,
    isfilterdupe = true,
)
~~~

for the 12RIL, the EUNAM, and the Merged, but not the MAGIC because it consists of only one subpopulation. Here `genofile` is the required genotypic data file in the VCF format, `pedfile` is the pedigree file, `minmaf` filters for markers with minor allele frequency *>*= 0.05, and `missfilter` filters for markers with genotype missing fraction in offspring *<* 0.95 for the 12RIL and the EUNAM and `missfilter = (f,o) -> o < 0.98` was used for the merged population because of a larger population size.

Then, we performed map construction using the function `magicmap` in the RABBIT

~~~
magicmap(genofile2,pedfile2;
    model = "depmodel",
    ncluster = 10
)
~~~

where `genofile2` and `pedfile2` resulted from `magicfilter`, `model=“depmodel”` specifies the population is homozygous, and `ncluster=10` specifies 10 linkage groups for maize.

Next, we performed map refinement using the function `magicimpute` in the RABBIT

~~~
magicimpute(genofile2,pedfile2;
    model = "depmodel",
    mapfile = mapfile_resulted_from_magicmap,
    skeletonsize = 100
)
~~~

where `mapfile` resulted from `magicmap` and `skeletonsize=100` denotes selecting 100 skeleton markers to piece-wisely scale the final genomic length.

Finally, we performed haplotype reconstruction for the merged population using the function `magicreconstruct` in the RABBIT

~~~
magicreconstruct(genofile3,pedfile2;
    model = "depmodel",
    hmmalg = "viterbi",
)
~~~

where `genofile3` resulted from `magicimpute` and `hmmalg=“viterbi”` specifies the Viterbi algorithm for haplotype reconstruction. The results were used to calculate the distribution of the number of recombination breakpoints.

### Apple CP

For the apple CP, we first performed data filtering using the function `magicfilter` in the RABBIT

~~~
magicfilter(genofile,pedfile;
    isfounderinbred = false,
    minmaf = 0.15,
    missfilter = (f,o) -> o < 0.5,
)
~~~

where `isfounderinbred = false` indicates founders are outbred.

We then performed genotype calling using the function `magiccall` in the RABBIT

~~~
magiccall(genofile2,pedfile2;
    isfounderinbred = false,
    israwcall = false,
    minmaf = 0.15,
    maxmiss = 0.5,
    threshcall = 0.9
)
~~~

where `genofile2` and `pedfile2` resulted from `magicfilter`, `israwcall` specfies whether to perform raw calling or single-site calling, `threshcall=0.9` specify the threshold for calling founder and offspring genotypes, and `maxmiss=0.5` indicates deleting markers with the fraction of uncalled offspring genotypes > 0.5.

We next performed map construction using the function `magicmap` in the RABBIT

~~~
magicmap(genofile3,pedfile2;
    isfounderinbred = false,
    ncluster = 17,
)
~~~

where `genofile3` resulted from `magiccall` and `ncluster=17` specifies 17 linkage groups for apple.

We next performed map construction using the function `magicimpute` in the RABBIT

~~~
magicimpute(genofile3,pedfile2;
    isfounderinbred = false,
    mapfile = mapfile_resulted_from_magicmap
)
~~~

where `mapfile` resulted from `magicmap`.

Finally, we performed haplotype reconstruction using the function magicreconstruct in the RABBIT

~~~
magicreconstruct(genofile4,pedfile2;
    isfounderinbred = false,
    hmmalg = "viterbi",
)
~~~

where `genofile4` resulted from `magicimpute` and `hmmalg = “viterbi”` specifies the Viterbi algorithm.

## Supplementary figures

**Figure S1:**
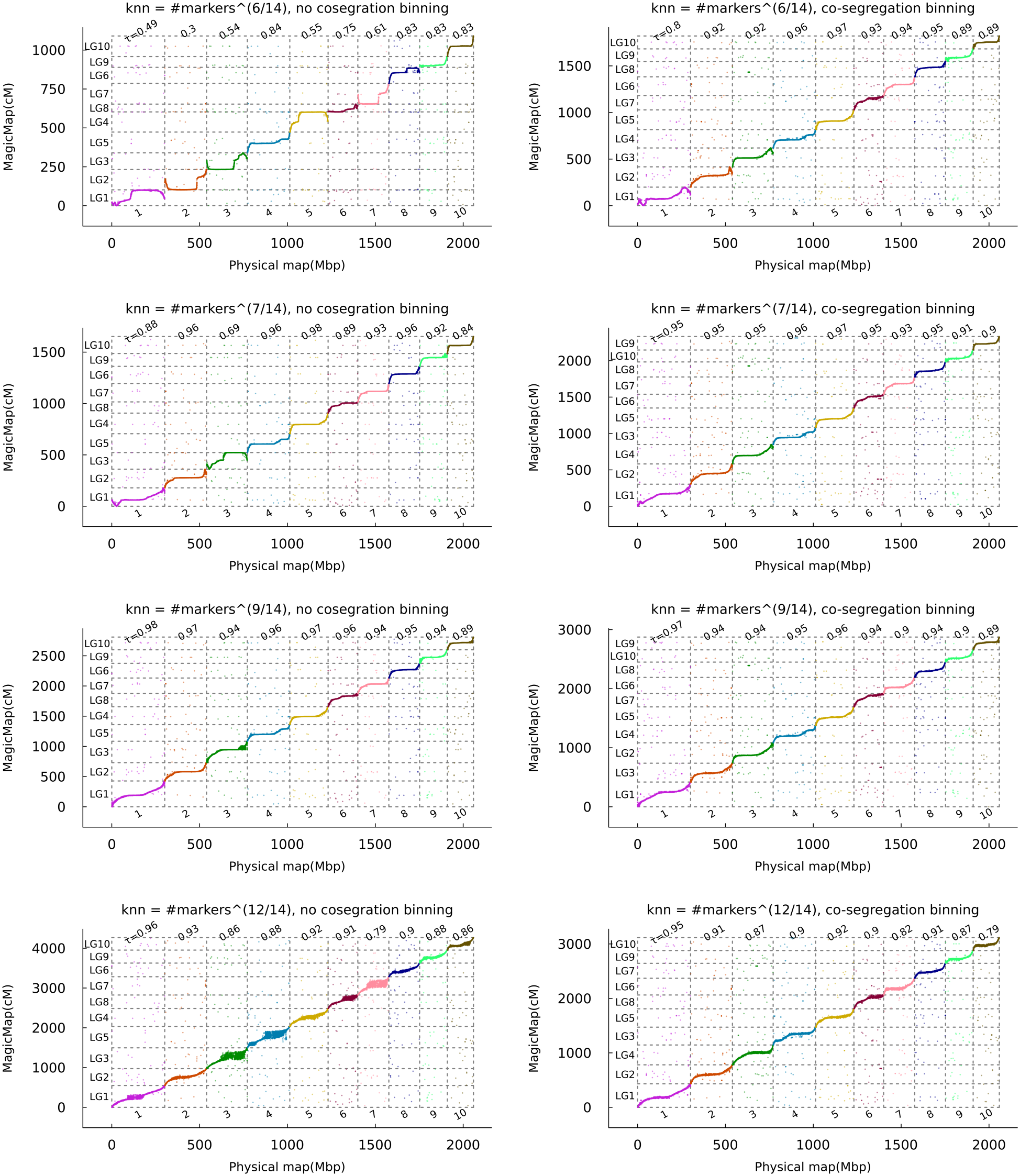
Comparisons of MagicMap with the physical map in the 12RIL. The left and right panels show the results without and with cosegregation binning, respectively. The panels in the rows from top to bottom were obtained using *knn* = (#*markers*)^*x*^ with *x* = 6*/*14, 7*/*14, 9*/*14, and 12*/*14, respectively.

